# AbLab: A Multi-Instance, Multi-Task Model for Antibody Developability Predictions

**DOI:** 10.64898/2026.12.16.773401

**Authors:** Deepti Kannan, Murat Dundar, Kyle McCrocklin, Lucas Attia, Leila Rahimifard, Zach Rollins, Anshul Kanakia, Mahit Vaddadi, Qing Chai, Stephanie Truhlar, Andrew Charles Adams, Erik Drysdale, Petar Stojanov, Sam Holo, Fredrick Ayivor, Nisha Nanda, Aliza Apple, Krishna Chodavarapu

**Author notes:** These authors contributed equally (Deepti Kannan, Murat Dundar).

## Abstract

Monoclonal antibodies (mAbs) must satisfy multiple biophysical developability criteria to become viable therapeutics. These properties are measured by *in vitro* assays that are slow and consume purified material; *in silico* models predictive of assay readouts can therefore help scientists prioritize molecules for experimental characterization. We present AbLab, a multi-task machine learning (ML) model that predicts developability endpoints directly from antibody sequence. By incorporating multiple task heads, one per developability assay, on top of a shared encoder of per-residue biophysical features and position-aware annotations, AbLab can learn across heterogeneous datasets without forcing harmonization. AbLab was trained on approximately 97,000 measurements spanning 35 developability endpoints and nearly 10,000 unique antibodies. These comprise therapeutic molecules from Lilly’s discovery programs and a diverse set of mAbs selected from the Observed Antibody Space and assayed for the purpose of model training. Models were trained and evaluated on out-of-distribution splits from a multi-task-aware splitting algorithm. We show that modeling the antibody constant regions yields significant performance gains on thermal stability tasks. Multi-task learning outperformed single-task models on data-starved tasks, demonstrating the benefit of a shared encoder that learns from larger developability datasets. On the public Ginkgo Datapoints GDPa1 and GDPa3 datasets, AbLab showed strong zero-shot performance on assays and molecules never seen in training.

## 1. Introduction

Monoclonal antibodies are a popular therapeutic modality, with over 200 marketed products and a late-stage clinical pipeline that has grown roughly eightfold since 2010^[1]^. Identifying binders with the required affinity and specificity to a target is only one component of antibody discovery. To be effective therapeutics, antibodies must also be expressed, formulated, and manufactured at scale, and behave favorably *in vivo*. The biophysical properties that influence an antibody’s ability to be developed into a clinical product are collectively termed “developability”, and like binding, they are determined by the antibody sequence.

Developability is assessed in discovery through a panel of *in vitro* assays selected as early surrogates for specific downstream risks^[2]^. Thermal unfolding transitions measured by nano differential scanning fluorimetry (nanoDSF) or differential scanning calorimetry (DSC) report conformational stability and are used as indicators of degradation risk under process and storage stress. Self-association measured by affinity-capture self-interaction nanoparticle spectroscopy (AC-SINS) informs the viscosity at the concentrations required for subcutaneous administration. Size-exclusion chromatography (SEC) and dynamic light scattering (DLS) are used to assess monomer purity and aggregate burden. Retention on a hydrophobic interaction column (HIC) reports surface-exposed hydrophobicity, which is associated with aggregation and nonspecific binding. Polyreactivity assays against baculovirus particles (BVP), cell lysate, or ovalbumin (OVA), together with heparin column retention, report the off-target surface interactions that promote nonspecific cellular uptake and faster clearance^[3][4][5]^. These properties are not independent. Sequence modifications that mitigate one liability frequently exacerbate another, so candidate selection is inherently multi-objective^[6]^.

Execution of this developability panel is constrained by purified material, assay throughput, and slow cycle times. Each assay consumes micrograms to milligrams of material per molecule, and expression, purification, and subsequent biophysical characterization can take weeks to months^[7]^. Consequently, *in silico* tools to assess developability risk could greatly accelerate discovery programs by enabling the triaging and ranking of candidates for experimental characterization. Physics-based *in silico* tools include the therapeutic antibody profiler (TAP)^[8]^, AggreScan3D^[9]^, Spatial Aggregation Propensity^[10]^, and Spatial Charge Map^[11]^.

Machine learning (ML) models have also been increasingly utilized for developability assessment. Because labeled developability datasets are small, most prior ML approaches involve simple models built on sequence- or structure-derived biophysical features that correlate with assay readouts^[12][13][14]^. Protein language models (PLMs) also provide powerful learned representations of antibody sequences which can be fine-tuned or adapted to individual developability endpoints. Recent benchmarking, however, has shown that simple baselines such as one-hot encodings match or exceed PLM embeddings once a dataset exceeds approximately 10³ labels^[15]^. In addition, the best-performing PLM differs from endpoint to endpoint^[16]^, and controlling for germline edit distance removes a significant fraction of a PLM’s predictive power^[15]^. However, all modeling approaches are limited by the availability of antibody developability data. Most datasets generated in the context of real drug discovery programs have limited sequence diversity, and publicly available intentionally diversified datasets are limited in size^[17]^.

The majority of developability measurements reside within individual organizations, generated across different instruments, protocols, and contract research organizations. Federated learning offers a route to learn from this data without forcing harmonization or raw data sharing^[18]^. In a federated model, a representation of an antibody sequence is learned by a shared encoder, which is trained jointly along with partner-private task heads, one for each assay. The shared encoder must be flexible enough to learn across two axes of variability: different developability properties, and different assay protocols for measuring those properties. We refer to each (property, assay) pair as an *endpoint* or *task*. To learn from different endpoints, the architecture must therefore perform multi-task learning.

Here we present AbLab, a multi-task antibody developability prediction model hosted in Lilly TuneLab, a collaborative artificial intelligence and machine learning (AI/ML) platform developed by Eli Lilly and Company to accelerate preclinical drug discovery across antibody and small molecule programs. AbLab is trained on approximately 97,000 measurements, spanning 35 developability endpoints and nearly 10,000 unique antibodies. The training set contains a unique mix of therapeutic antibodies drawn from Lilly internal discovery programs and diverse human antibody sequences profiled by two contract research organizations (CROs) for the purposes of model training.

AbLab makes three architectural contributions. First, the representation is constructed from per-residue biophysical and regional descriptors rather than protein language model embeddings, yielding a compact trunk that is inexpensive to train and transferable to diverse tasks. Second, each antibody is represented as a bag of instances (regions of the sequence), and a task-specific instance scorer learns to weight different regions differently for different endpoints. This is motivated by the observation that developability properties have distinct sequence region determinants. For example, surface hydrophobicity measured by HIC is dominated by the CDR loops^[19]^, whereas the first thermal unfolding transition of an IgG is assigned principally to the CH2 domain^[20]^. Third, AbLab encodes the constant regions of heavy and light chains explicitly through learned embeddings, in contrast to the variable-domain-only inputs used by most published developability models. We show that explicitly modeling the constant regions drives large performance gains on thermal stability tasks.

We evaluate AbLab on out-of-distribution held-out splits across all deployed endpoints, and then on an external benchmark generated independently with different assay protocols than those that generated the training data. We demonstrate that the scale and diversity of the AbLab training data, along with the novel architecture, enables the model to generalize both to new sequences and to new assays.

## 2. Data & Splits

### 2.1 Datasets

AbLab’s training data draws from Lilly’s proprietary internal monoclonal antibody (mAb) discovery campaigns as well as a dataset of diverse mAbs generated by two Contract Research Organizations (CROs), which we intentionally commissioned for the purposes of model training. Together, these sources comprise nearly 10,000 unique mAbs and nearly 97,000 individual data points spanning 35 developability endpoints.

#### Developability data on diverse mAbs from two contract research organizations

To generate developability data on a diverse panel of mAbs, we curated a subset of human, paired heavy-and-light-chain sequences from the Observed Antibody Space (OAS)^[21]^, a public database compiled from immune repertoire sequencing studies. The sequences were selected using an internal diversity-sampling tool that embeds antibody variable-domain sequences into AbLang^[22]^ representation space, clusters the resulting vectors with k-means, and then samples molecules from across clusters to maximize coverage of the observed sequence landscape. About a quarter of the selected sequences were sampled from the OAS subspace most proximal to Lilly internal molecules.

The diverse mAbs were expressed and assayed by Twist and GenScript, which measured several developability endpoints covering thermal stability (nanoDSF; DLS), self-interaction (AC-SINS), aggregation (DLS, aSEC), hydrophobicity (PAIA HIC fluorescence), and polyreactivity to OVA and BVP. While the endpoints covered by the Twist and GenScript datasets are similar, each CRO’s assay protocols are slightly different.

#### Program-related data

AbLab was also trained on internally generated measurements from Lilly’s discovery programs, including but not limited to hydrophobicity (HIC retention time), self-interaction (AC-SINS), non-specific binding (MSD NSB), surface charge (heparin retention time), thermal stability (DSC, nanoDSF), solubility (PEG precipitation in H6 and PBS buffers), and Dendritic Cell internalization index, which signals immunogenicity risk. Unlike the antibodies in the CRO datasets, this program-related data represents clinically relevant mAbs that were designed, expressed, and characterized in the context of real drug development campaigns.

The Fv sequences from the three data sources span many regions of AbLang-1 embedding space occupied by paired human antibodies from the OAS (Figure 1a). The OAS reference was constructed by clustering all 2.6 million paired human OAS sequences at 60% sequence identity and retaining one representative from each cluster of at least five sequences. These clusters contain 88% of all OAS sequences. A subset of molecules, predominantly from Lilly, lies outside the reference field (Figure 1a). For display, 1,000 unique molecules per source are shown, selected by grid-based subsampling.

**Figure 1.**
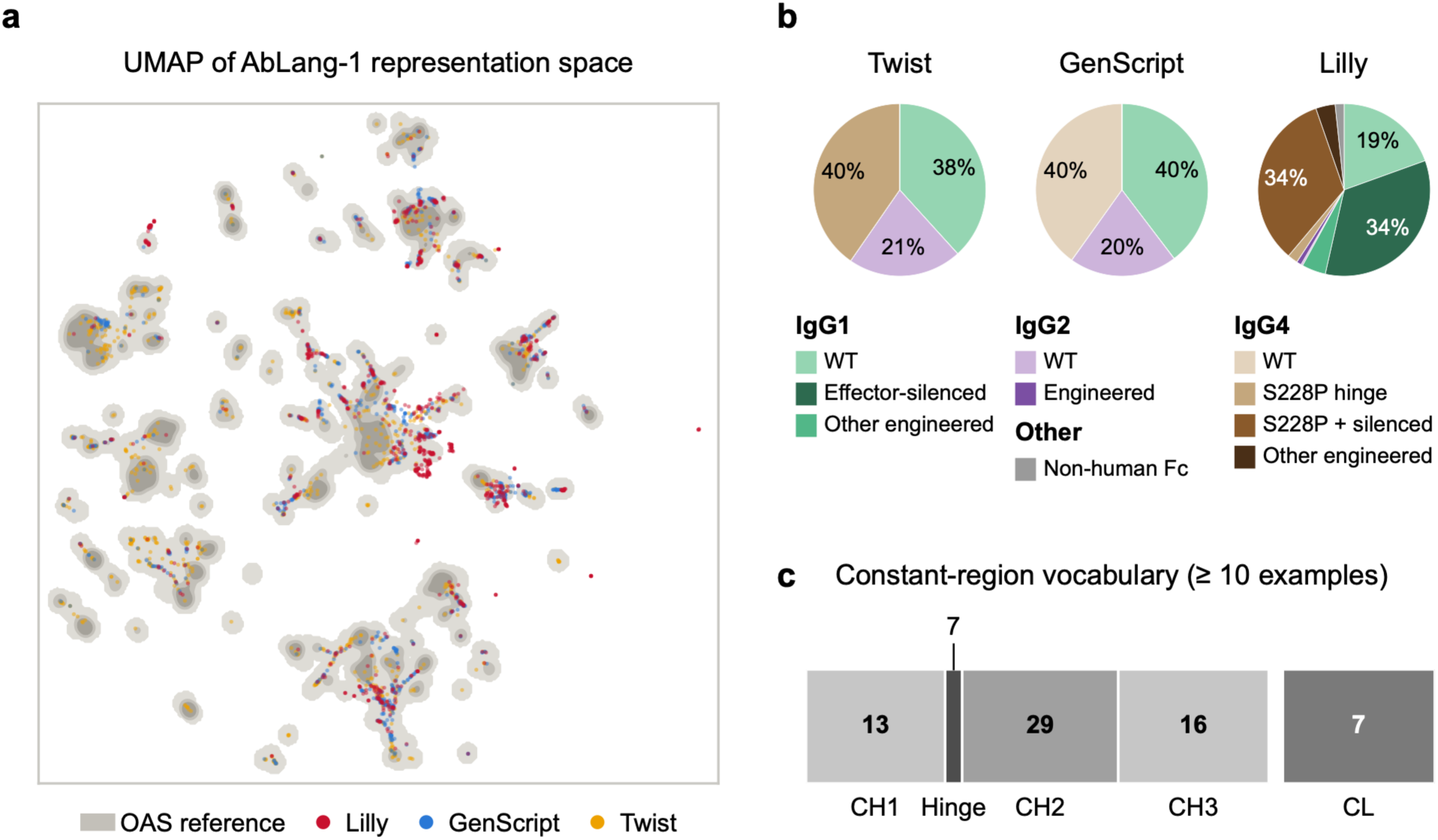
(a) UMAP^[23]^ of AbLang-1 embeddings (heavy- and light-chain concatenated and l2-normalized; cosine distance) for AbLab Fv sequences, colored by source, overlaid on 15,139 cluster representatives of paired human antibodies from the Observed Antibody Space (OAS; grey). The pale grey outline is the union of 0.5-UMAP-unit discs around each representative; darker bands enclose the densest 75% and 95% of representatives, weighted by cluster size. 1,000 unique molecules are shown per source, sampled on a 0.42 UMAP-unit grid with one randomly selected molecule per occupied cell and the remaining points drawn at random. Point density therefore does not reflect local abundance. (b) Heavy-chain Fc format for each data source, shown as a percentage of that source’s molecules. (c) Number of distinct constant-region sequences with at least 10 training examples in each compartment of the Sliding-Window Multiple Instance Learning (SW-MIL) model’s constant-region vocabulary.

Twist and GenScript molecules are distributed roughly 40/40/20 across wildtype IgG1/IgG4/IgG2, except that Twist IgG4 molecules carry the hinge-stabilizing S228P mutation^[24]^ (Figure 1b). Lilly molecules are almost entirely IgG1 (58%) or IgG4 (39%) and about 80% carry Fc modifications, most of which are for effector silencing (about two-thirds of Lilly molecules). The constant-region sequences across these formats form the AbLab v2 model’s constant-region vocabulary (Figure 1c; Section 3.1).

The combination of these three sources is central to AbLab’s generalization capability. The CRO-generated data provide breadth across Fv sequence space, while the Lilly program-related data contribute Fc formats and other Fv modifications used in therapeutic antibody development.

### 2.2 Multi-Objective Agglomerative Train-Validation-Test Splits

During model development, we generated multi-task aware splits using a novel splitting algorithm termed Multi-Objective Agglomerative Train-val-test splitter (MOAT). MOAT splits the data into *N_F_*=10 roughly equal-sized folds to minimize sequence-identity leakage and maintain coverage of all endpoints and their assay value distributions across folds.

#### MOAT minimizes sequence identity similarity and maximizes task coverage across folds via simulated annealing

Pairwise sequence similarity, *S_ij_*, is computed with MMseqs2^[25]^ over the heavy- and light-chain variable domains (VH + VL) of all *M* sequences in the 35-task dataset. The matrix ***S*** ∈ ℝ*^M^*^×*M*^ is then clustered by average-linkage agglomerative clustering, yielding *N_C_* clusters. Clusters are randomly assigned to the *N_F_* folds and cluster assignments ***π***, where *π_i_* ∈ {1, 2, …, *N_F_*} denotes the fold assigned to molecule *i*, are optimized according to objective *E*(***π***) via simulated annealing. Possible moves include swapping two clusters between folds or moving one cluster to a new fold. Proposals that violate either of two hard constraints are rejected outright: the number of molecules in each fold must be within ±10% of its target size (M / N_F_), and every fold must hold at least 70% of its proportional share of each task’s labeled molecules. For example, if a task has 1000 unique molecules, each of the 10 folds should have at least 70 of that task’s labeled molecules. Valid proposals ***π*** → ***π***′ are accepted with probability

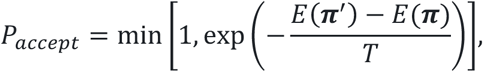

where *T* is the simulated annealing temperature. The objective being minimized, *E*(***π***), is a weighted sum of sequence identity leakage *L*(***π***) and a task coverage imbalance term, *C*(***π***), with mixing weight *α*,

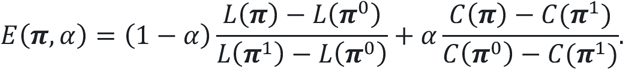

*L*(***π***^0^) and C(***π***^0^) denote the values of the leakage and task coverage imbalance terms achieved when optimizing solely for the leakage criterion, ***π***^0^ = argmin***_π_***[*E*(***π***, 0)], and analogously for ***π***^1^ = argmin***_π_***[*E*(***π***, 1)]. These terms are used to normalize the two objectives by their achievable ranges so that the mixing weight *α* has consistent meaning. Here, we choose *α* = 0.1 to prioritize minimizing leakage across folds.

For a given fold assignment, leakage is computed as the sequence similarity between molecule *i* and its nearest neighbor outside of its fold, summed over all molecules in the dataset,

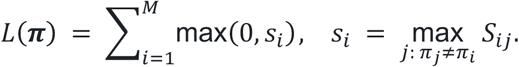

The task coverage imbalance is the sum of two reduced *χ*^2^ statistics averaged over the *N_T_* tasks,

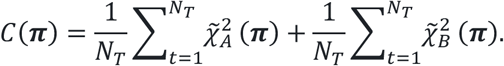

For a given task, the first term seeks to balance the number of each task’s data points across folds in proportion to fold size. The second term seeks to balance the coverage of each task’s labeled assay values across (fold, assay value bin) pairs in proportion to the assay value distribution. For both terms,

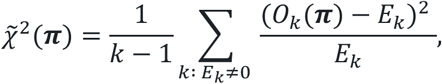

where *k* is the number of categories in the *χ*^2^ distribution (*k* = *N_F_* folds for term A, and *k* is *N_F_* folds multiplied by the number of assay value bins for term B). The statistic measures the deviation in the observed number of points in each category, *O_k_*(***π***), from the expected number in proportion to fold size and assay value distribution. Normalizing by *k* − 1 puts tasks with different numbers of assay value bins on a common scale.

The above simulated annealing procedure was repeated using different initial numbers of sequence identity clusters *N_C_*, corresponding to different sequence similarity thresholds for average-linkage agglomerative clustering. For each value of *N_C_*, clusters were randomly assigned to the 10 folds with 60 different seeds run in parallel. The final fold assignments which satisfied both hard constraints and produced the minimum objective utilized *N_C_* = 1530 clusters, corresponding to a sequence identity threshold of 0.86 for clustering.

#### Multiple splits, ranked by out-of-distribution scores, are constructed and utilized for model development

Folds were then ranked by their sequence identity separation from the other 9 folds, and renumbered so that fold 0 is the most out-of-distribution and fold 9 the least. Split1 holds out fold 0, split2 fold 1, and so on, and each split’s validation fold is paired to its test fold to maximize the dissimilarity between the two (Appendix A1). The out-of-distribution metric for fold *f* is the mean nearest-neighbor similarity *s̅*(*f*, *g*) between it and each other fold *g*, averaged over the 9 folds,

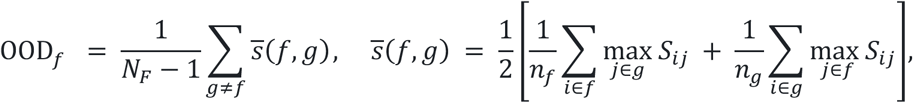

where 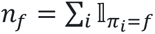 and 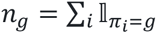 are the numbers of molecules in folds *f* and *g*, respectively. A lower score indicates a larger separation (lower sequence similarity) between fold *f* and the rest of the dataset.

Figure 2 shows the distribution of the Fv sequence similarity between test set molecule *i* and its nearest neighbor in the training set for all 5 splits used for model development. The 5 splits show similar levels of test set leakage, with a mean reduction of 13.0% compared to a random split with matched fold sizes. Note that sequence similarity is computed over the entire variable domain sequences, including framework regions, which account for the majority of the sequence similarity across folds. On small tasks, performance can vary considerably depending on the split. We therefore assess mean performance on all 5 splits during development and deploy the most out-of-distribution split, split 1.

**Figure 2.**
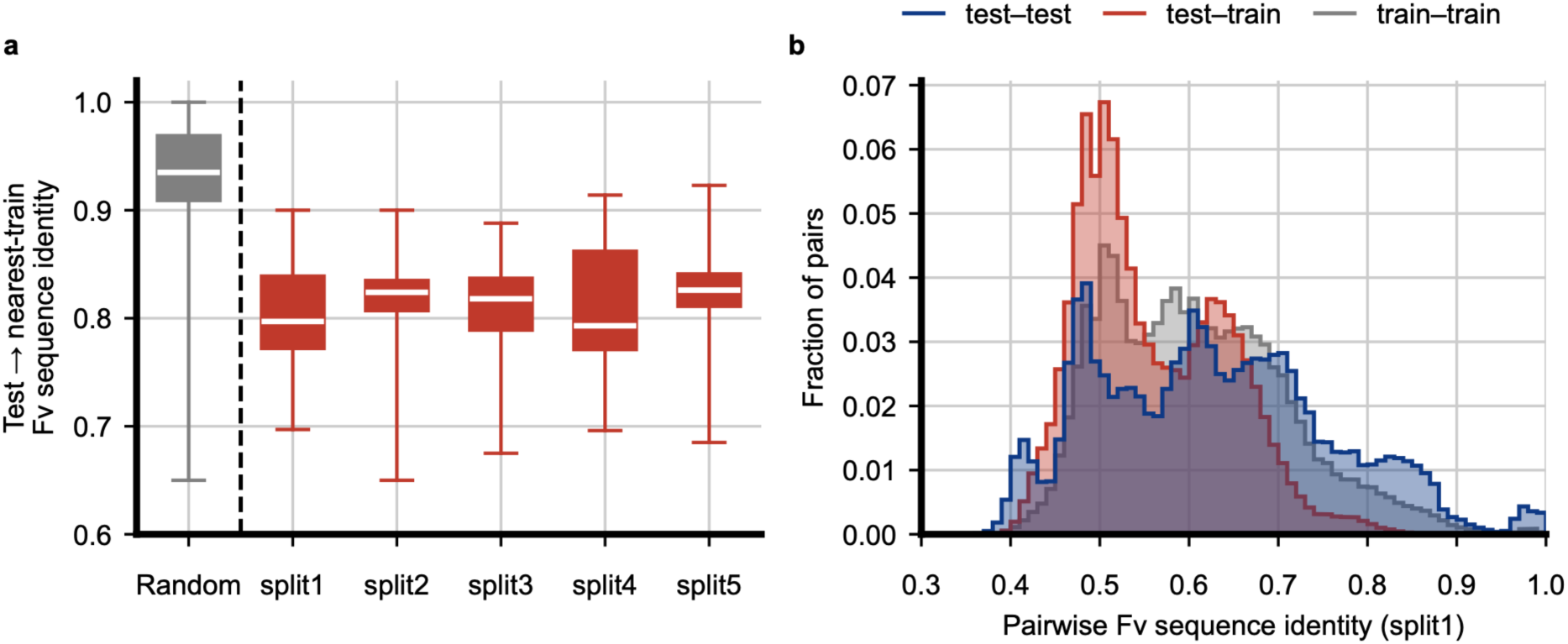
(a) Distribution of test set leakage, defined as the sequence identity between a molecule inside of the test set to its nearest neighbor in the train set, for all 5 splits generated by Multi-Objective Agglomerative Train-val-test splitter (MOAT). Box plot whiskers show minimum and maximum test-train nearest neighbor identity, and boxes span the interquartile range (25th–75th percentile) with the median marked by the center line. The 5 splits are generated from the same 10 folds by choosing different folds to be the test and validation sets, leading to a roughly 80/10/10 split. Leakage from MOAT splits is compared to that of a random 80/10/10 split (pooled distribution across 20 seeds). (b) Pairwise Fv sequence identity distribution within test set, within train set, and across train and test sets for the deployed split 1.

The deployed models are trained using Split 1 on all 35 task endpoints, exploiting multi-task learning to share representations across related endpoints. For deployment, we retain only the subset of task heads for which the held-out test-set Spearman rank correlation exceeds 0.4 and the coefficient of determination is non-negative (R² ≥ 0), yielding 22 task heads.

## 3. Model Architecture

Both the previously deployed **AbLab v1** model and the new **AbLab v2** model frame developability prediction as a multi-task, multiple-instance learning (MIL) problem. Each antibody is represented as a *bag* of instances, contiguous sequences of residues. Instance embeddings are pooled by a task-specific attention mechanism into a single task-specific bag embedding, which is then mapped to a scalar prediction by a task-specific head. The two models differ chiefly in (a) how the bag of instances is constructed and featurized, and (b) whether constant-region sequence (isotype) information is used at all. We describe the new model first, then the older deployed model for comparison.

### 3.1 AbLab v2: Sliding-Window Multi-Instance Learning (SW-MIL)

#### Per-residue featurization

Unlike the previously deployed model, SW-MIL does not use a protein language model to embed each residue. Instead, every residue *r* in the variable-domain sequence of each chain (heavy/light) is mapped to a feature vector ***x****_r_* ∈ ℝ^19^ formed by concatenating a 14-dimensional binary vector of biophysical descriptors and a 5-dimensional vector of residue-position-aware annotations. This featurization allows the model to capture both intrinsic amino acid chemistry and positional context within the sequence.

The 14 biophysical descriptors are binary indicators of the residue’s physicochemical properties (Table S1). The remaining 5 dimensions are binary region/chain flags [FR, CDR1, CDR2, CDR3, is_heavy]: FR is 1 if the residue falls in a framework region (FR1/FR2/FR3/FR4), CDR1/CDR2/CDR3 mark which CDR loop (via IMGT numbering^[26]^) the residue belongs to, and is_heavy is 1 for a heavy-chain residue and 0 for a light-chain residue.

#### Sliding-window bag construction

A window of size ℎ residues slides with stride *s* independently along each chain’s variable-domain sequence (Figure 3), producing floor((*L* − ℎ)/*s*) + 1 window instances per chain, where *L* is the chain length. Each window’s ℎ residue feature vectors are concatenated into a window instance vector of size h*19 (production, h=30). The antibody *bag* consists of the window instance vectors from both the heavy and light chains, typically yielding several hundred instances per antibody.

**Figure 3.**
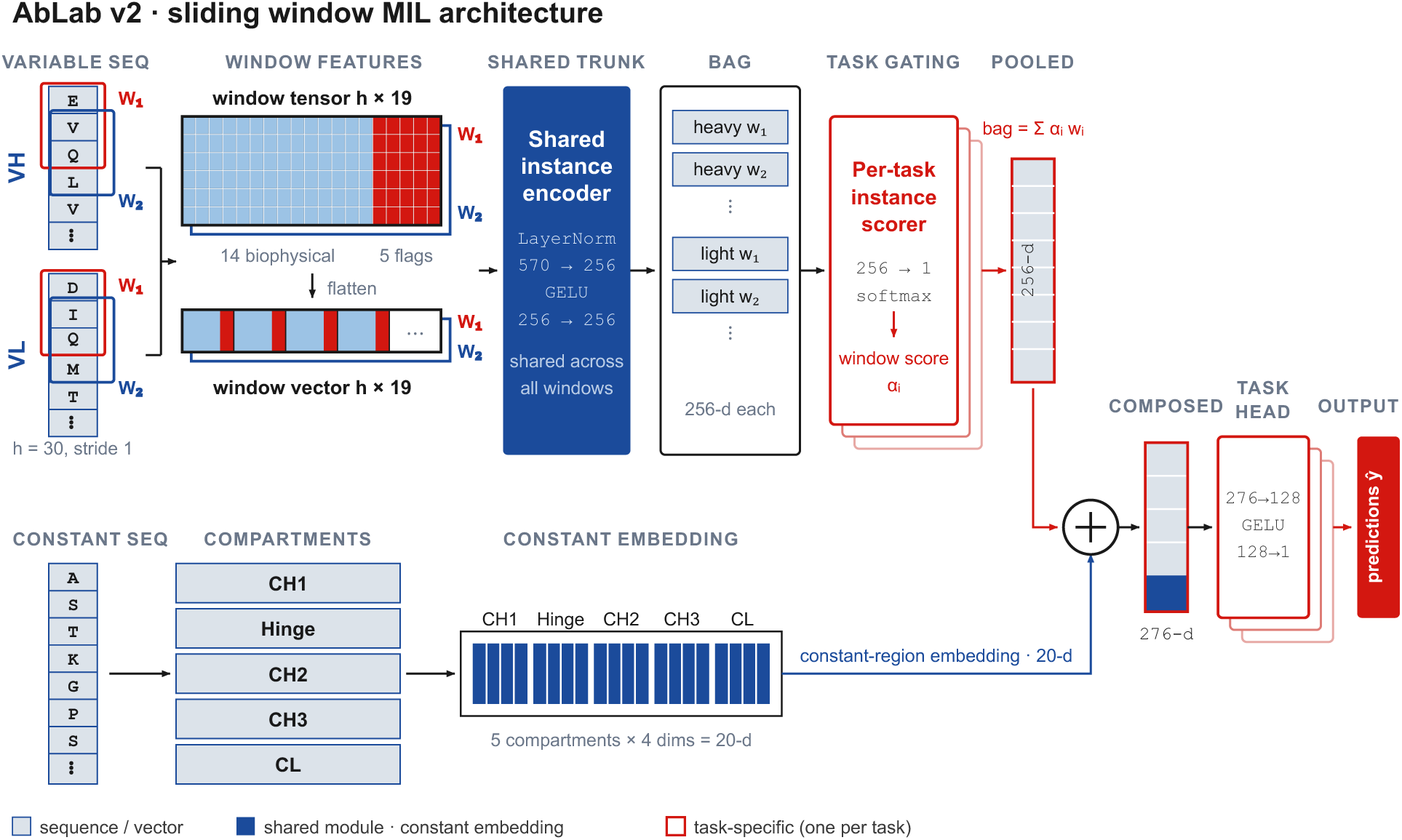
A window of size h=30 slides along each of the VH and VL sequences with stride s=1. Each residue is characterized by a 19-d vector of biophysical features and region flags. All h x 19 window tensors are flattened and processed by a shared instance encoder. Instances are scored by a linear per-task scorer and pooled into a bag-level embedding, which is concatenated with a 20-d embedding of the constant region sequence. The concatenated embedding enters each of the task heads, which generate per-task predictions.

#### Shared trunk (instance encoder)

Every window instance, regardless of chain or position, is passed through the same shared trunk: LayerNorm → Linear(570→256) → GELU → Dropout → Linear(256→256) → GELU → Dropout, producing a 256-dimensional window embedding. Because the trunk’s weights are shared across all instances in the bag, the model can generalize across chain lengths and window positions.

#### Task-specific instance gating

For each task t, a dedicated linear scorer Linear(256 → 1) assigns a scalar score to every window embedding in the bag; a softmax over all instances yields instance weights, and the task’s bag embedding is their weighted sum.

#### Constant-region context embedding

The key architectural addition in the new model is a learned representation of the antibody’s constant region sequence; in contrast, the previously deployed model only took in as input the variable domain sequences. Each antibody’s constant region is split into 5 compartments — heavy CH1, heavy hinge, heavy CH2, heavy CH3, and light CL. For each compartment, a categorical vocabulary of observed sub-sequences is built from the training split only (Figure 1c); any sub-sequence with fewer than 10 occurrences is mapped to a reserved out-of-vocabulary “other” token, as are any sequences never seen during training (e.g. at inference time). Each compartment has its own learnable embedding table with 4 embedding dimensions per compartment, and the 5 compartment embeddings are concatenated into a 20-dimensional constant-region embedding vector.

#### Fusion and task heads

The task-specific pooled bag embedding encoding the variable regions (256-d) is concatenated with the constant-region embedding vector (20-d) into a 276-dimensional composed feature vector, which is passed through a task-specific 2-layer head: Linear(276→128) → GELU → Dropout → Linear(128→1), trained with per-task mean squared error (MSE) loss.

### 3.2 AbLab v1: AbLang Fixed Region Multi-Instance Learning

#### Featurization

Each antibody’s heavy and light chain sequences are numbered with ANARCI^[27]^ (Kabat scheme^[28]^; Figure 4) to delineate 6 CDR loops — H-CDR1 (31–35), H-CDR2 (50–65), H-CDR3 (95–102), L-CDR1 (24–34), L-CDR2 (50–56), L-CDR3 (89–97) — plus the full heavy (VH) and light (VL) variable-domain sequences (including framework regions), giving 8 fixed, named regions per antibody. Each of the 8 region substrings is independently encoded by AbLang (heavy- and light-chain-specific models as appropriate) and mean-pooled over residues into a 768-dimensional embedding. The AbLang embedding is then concatenated with a 36-dimensional vector of biophysical sequence-derived features computed over the same antibody region (see Table S2 for the full feature list), giving an 804-dimensional instance vector. Every antibody becomes a bag of exactly 8 instances, one per region.

**Figure 4.**
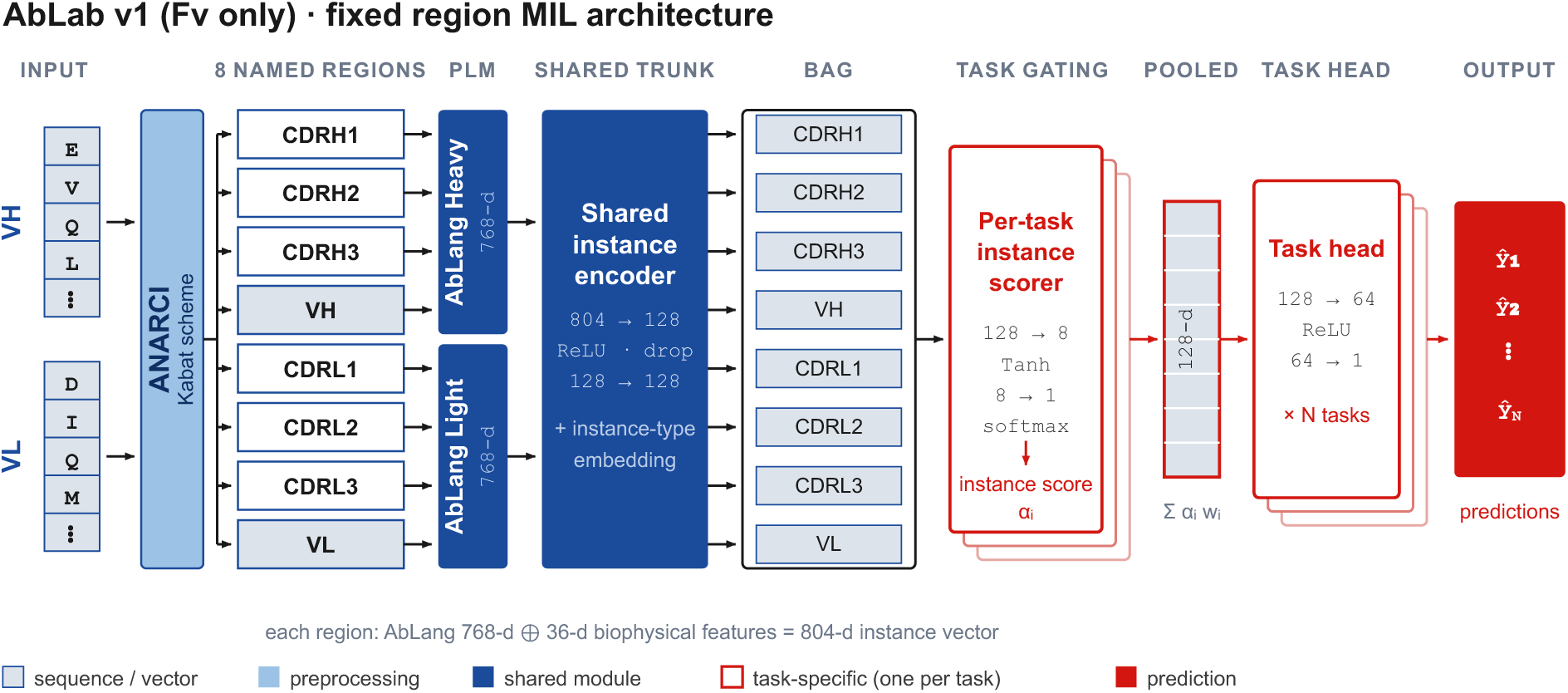
VH and VL sequences are divided into 8 regions via ANARCI and embedded with AbLang (mean pooled across residues in the region). These 8 vectors are processed by a shared instance encoder, and the 8 instances are pooled via a per-task instance scorer into a task-specific bag level embedding, which then enters each task head to produce per-task predictions.

#### Shared instance encoder

All 8 instance vectors pass through the same shared instance encoder, a 2-layer MLP: Linear(804→128) → ReLU → Dropout → Linear(128→128) → ReLU → Dropout (hidden_dim = 128). A learned instance-type embedding (one of 8, indexed by the region’s fixed position in the bag) is then added elementwise to each instance’s encoded representation, letting the shared encoder’s downstream attention distinguish which of the 8 regions a given instance came from.

#### Task-specific attention gating

For each task, a dedicated attention network scores the 8 instance encodings: Linear(128→8) → Tanh → Linear(8→1), followed by a softmax over the 8 scores to obtain attention weights. The task’s bag embedding is the attention-weighted sum of the 8 instance encodings. This is the attention-based MIL pooling of Ilse et al. (2018)^[29]^, which replaces a fixed pooling operator (e.g. mean or max over instances) with a learned, per-task scoring function, so that instances most relevant to a given label can be weighted more heavily and the resulting attention weights are directly interpretable as each region’s contribution to the prediction.

#### Task head

The task-specific bag embedding is passed through a task-specific 2-layer MLP head (Linear → ReLU → Dropout → Linear → 1) trained with MSE loss.

#### Auxiliary tasks

In addition to the labeled developability endpoints, AbLab v1 is trained with 6 auxiliary regression tasks — one composite developability-risk score per CDR region (CDRH1, CDRH2, CDRH3, CDRL1, CDRL2, CDRL3) computed over a set of nearly 100,000 unlabeled antibody sequences from the OAS. Each composite score is a fixed weighted sum of 11 biophysical sequence features from Table S2 (net charge, charge-run lengths, hydrophobic-run length, aromaticity, deamidation-site counts, instability index, and sequence length), evaluated on the corresponding CDR loop sequence. Each feature is first z-scored using the mean and standard deviation over all CDR loops in the unlabeled set. The auxiliary head receives only the full-chain instance embedding (VH for heavy-chain CDRs, VL for light-chain CDRs) and regresses the per-CDR scores from it, so that the shared trunk learns to encode loop-level developability features in its full-chain representation. The auxiliary loss is used only in Phase 1 and is added after PCGrad with weight *λ*_auxiliary_ = 1.0.

## 4. Training Recipe

Both models are trained with the same multi-task training scheme. Architecture and training hyperparameters for each are listed in Table S3.

### Two-phase training

Training proceeds in two phases. In Phase 1, the shared trunk (instance encoder) and all task-specific components (attention scorers and task heads) are trained jointly. The shared trunk receives one gradient contribution per task; before these are combined, PCGrad^[30]^ performs gradient surgery. For each pair of tasks whose gradients with respect to the shared trunk are conflicting (negative cosine similarity), one task’s gradient is projected onto the normal plane of the other’s, removing the conflicting component. This reduces destructive interference between dissimilar tasks that share the trunk. Phase 1 runs for up to a fixed epoch budget with early-stopping patience on the sample-weighted mean validation loss across all tasks.

In Phase 2, the shared trunk is frozen and only the task-specific attention scorers and task heads continue training. Each task’s head is checkpointed independently at the epoch where that task’s own validation loss is lowest. Phase 2 stops after the patience budget is exhausted with no task showing improvement. At evaluation time, a composite model is assembled from the shared trunk plus each task’s individually best-performing head. This two-phase recipe lets each task’s head keep adapting to a fixed shared representation without further disturbing other tasks’ gradients through the trunk.

### Proportional task sampling

Every training step draws one batch from each currently active task and combines their gradients. The number of steps per epoch is set by the smallest task, so the smallest task sees its data exactly once per epoch. A task with many more samples than this would only use a fraction of its data each epoch, while a task only modestly larger than the smallest would cycle through its data multiple times. To prevent this imbalance, tasks are not all active every epoch. During a 10-epoch burn-in, all tasks participate. After burn-in, tasks with *n* ≥ 1000 labeled samples remain active every epoch, and smaller tasks are included with probability *p* = *n*/1000, redrawn independently each epoch. This keeps each task’s expected training frequency roughly proportional to its dataset size.

### Differential learning rates

The shared trunk and the task-specific components (attention scorers + heads) are optimized with different learning rates. The trunk uses the base learning rate while task-specific components use 10× that rate, following the intuition that task-specific parameters need to adapt faster than the shared representation.

### Ensembled inference

Each model is trained from 10 independent runs using a fixed set of 10 predefined random seeds. At inference time, the mean of the 10 independent predictions provides the final ensembled prediction for each task.

## 5. Results

### 5.1 AbLab v2 outperforms AbLab v1 on out-of-distribution test sets by modeling constant regions

We first compare the sliding window MIL performance to the previously deployed AbLab v1 baseline using each task’s held-out test set (Figure 5), which was designed to be out of distribution (see Section 2.2). During model development, we evaluated performance on five out-of-distribution splits. The deployed model was trained on split 1 (the most out of distribution) and retains 22 task heads. For each task, we perform bootstrapping over the splits and the test set molecules, compute the mean Spearman delta between AbLab v2 and AbLab v1 over the 5 sampled splits, and calculate a Bonferroni-corrected p-value over the 22 comparisons.

**Figure 5.**
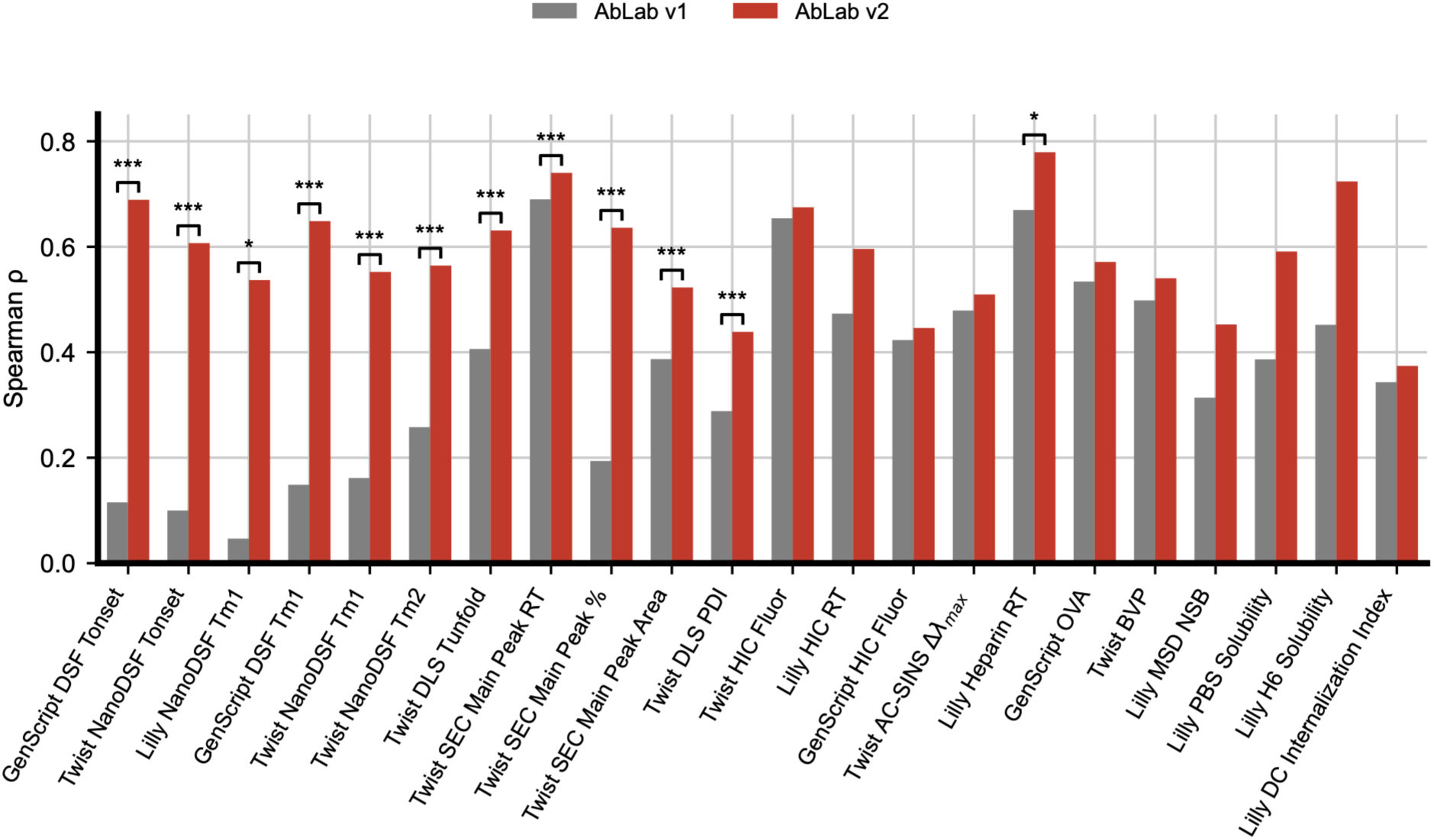
Mean held-out test-set Spearman ρ across five development splits for the 22 deployed task heads. SW-MIL (AbLab v2; full mAb) beats the previous AbLab baseline (AbLab v1; Fv only) on most tasks, with statistically significant gains (marked by *** for p<0.001 and * for p<0.05) for all thermal stability tasks, Twist SEC tasks, Twist DLS PDI, and Lilly Heparin RT.

The sliding window MIL model matches or exceeds the mean performance across splits of the previously released AbLab v1 baseline on all 22 deployed tasks (Figure 5). The largest and most statistically significant gains in performance are in the thermal stability tasks (Twist Tm1/Tm2/Tonset/Tunfold, GenScript Tm1/Tonset, Lilly Tm1), which characterize unfolding transitions that depend on the constant heavy chain domains. For IgG1 antibodies, the first transition (Tm1) is typically assigned to CH2 unfolding, the second (Tm2) to Fab, and the third to CH3^[20]^. Because the new model encodes constant-region sequences explicitly — an input the baseline lacked — it captures isotype-dependent variation in these transitions, explaining the larger performance boost on thermal stability tasks.

These results also highlight that the lightweight per-residue biophysical featurization of SW-MIL matches or exceeds the AbLang-based representation used in the previous release while greatly accelerating inference and training. This is consistent with prior work showing that simple encodings (e.g. one-hot) can match PLM-derived representations on antibody developability datasets of this scale^[15]^.

### 5.2 Multi-task learning benefits underpowered tasks compared to single-task learning

In a federated setting, multi-task models are required in order to learn a shared representation of antibody sequences from multiple, disparate datasets that cannot be harmonized. To test whether multi-task learning benefits smaller tasks or harms large tasks, we compared the SW-MIL multi-task model trained on all 35 tasks jointly to 35 independent single-task models with the exact same architecture and training recipe but with just a single task head. Note that additional performance gains on single task models could be achieved by searching over alternative architectures, choosing different featurizations for different tasks, or hyperparameter tuning each individual single task model. Here, we simply ask whether a one-size-fits-all single task version of the SW-MIL architecture outperforms the multi-task version.

Multi-task (MTL) and single-task (STL) SW-MIL models were trained on all 5 splits. We then grouped tasks based on the size of their training datasets, leading to four task bins: n>3000 training data points, 1900<n<2300, 1000<n<1600, and n<550. To assess statistical significance, we perform bootstrapping over three sources of variability, the split (model), the tasks within each bin, and the test set molecules. For each of the 10,000 bootstrapped test sets, we compute the mean difference in the test set metric (Spearman, Pearson, or R^2^) between MTL and STL over the sampled tasks in a bin and the 5 sampled splits. Bonferroni-corrected p-values over the four comparisons per metric were used to assess statistical significance.

Figure 6 shows that for tasks trained on less than or equal to ∼2300 data points, MTL shows statistically significant improvements over STL on Spearman, with deltas larger for smaller tasks. MTL is not significantly better than STL on the largest tasks because they are already trained on more than 3000 antibody sequences, where single-task models do not benefit from additional task heads. Importantly, the inclusion of additional task heads from smaller datasets does not harm performance on these larger tasks. Note that the smallest tasks also have larger bootstrap variance due to small test sizes.

**Figure 6.**
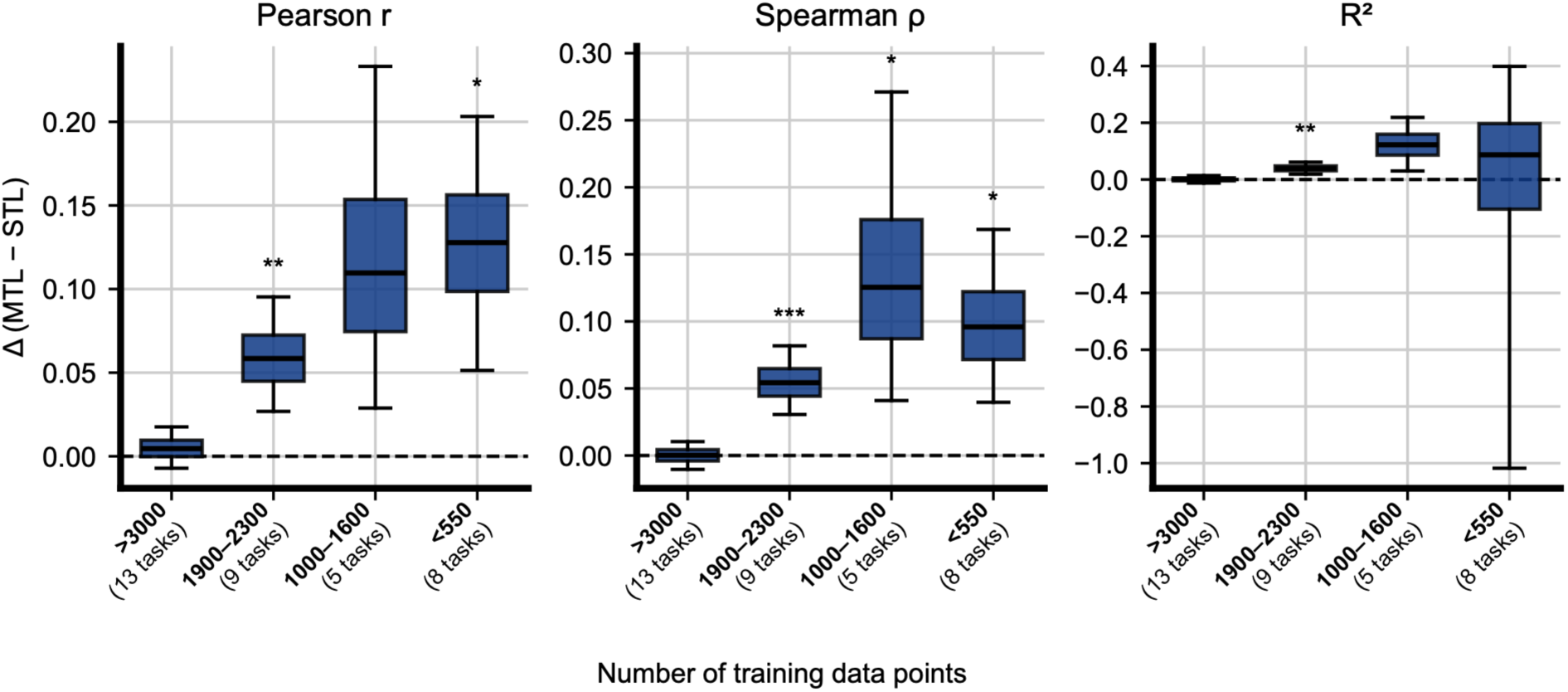
Mean difference in test-set metrics between multi-task (MTL) and single-task (STL) models computed via a three-level bootstrap over splits, tasks within each size bin (one draw shared across splits), and test-set molecules. Box plot whiskers show 90% confidence intervals (5th–95th percentile of the bootstrap distribution), boxes span the interquartile range (25th– 75th percentile) with the median marked by the center line. Asterisks denote Bonferroni-corrected significance across the four bin comparisons within each metric (*p<0.05, **p<0.01, ***p<0.001).

We also benchmarked AbLab v2 (SW-MIL) against four other single-task baselines: ridge regression and tabular in-context learning (TabICL v2)^[31]^, each on either AbLang1 embeddings or one-hot encodings of the Fv sequences, concatenated with one-hot encodings of the five constant-region segments. On tasks with n>1900 data points, SW-MIL maintains only a slight advantage over simple baselines, and is matched or exceeded by AbLang + TabICL on the largest tasks (Figure S1). For the two smaller task size bins, SW-MIL has a higher mean test Spearman correlation than all four baselines. These results suggest that multi-task training of the shared encoder with larger developability datasets could improve performance on smaller, data-limited tasks.

### 5.3 Evaluating AbLab on the Ginkgo Datapoints Competition Benchmark: A Case Study

The comparison in Section 5.1 measured the ability of AbLab to generalize to new sequences using the same assays (task heads). However, Lilly TuneLab members will use AbLab to predict developability measurements generated with their own assays, which may use entirely different protocols from those that generated the training data. To evaluate how AbLab generalizes to an unseen antibody test set profiled with a *different* vendor’s assays, we turn to the datasets from the Ginkgo Datapoints Antibody Developability (AbDev) competition^[32]^, which ran from September 8 to November 18, 2025. The training set (GDPa1) consists of 246 clinical-stage mAbs profiled across 13 developability endpoints with Ginkgo’s PROPHET-Ab platform^[17]^. The held-out test set (GDPa3), which was originally blinded during the competition and subsequently publicly released, comprises 80 diverse mAbs sampled from the Observed Antibody Space (OAS) and profiled with the same PROPHET-Ab platform. AbLab was not trained on any Ginkgo data, and none of the GDPa1 or GDPa3 mAbs overlap with the AbLab training set.

We first applied the 22 deployed AbLab task heads (trained exclusively on Twist, GenScript, and Lilly assays) directly to both the GDPa1 and GDPa3 mAbs to assess AbLab’s cross-vendor generalization capability. We then ask whether fine-tuning AbLab on the GDPa1 dataset could improve upon zero-shot inference on the held-out GDPa3 test set (analogous to the AbDev competition setup where the GDPa3 labels are blinded).

#### Cross-vendor inference shows task heads measuring the same property generalize to new assay protocols

We first examine the Spearman correlation of the 22 deployed AbLab task head predictions on the GDPa1 assays (Figure 7). Eight of the PROPHET-Ab assays have related task heads in AbLab matching the same underlying property, but measured with different assay protocols from Twist, GenScript, and/or Lilly. In 6 of these 8 cases, one of the property-matched task heads (outlined in red in Figure 7) had the highest rank-order correlation with the true GDPa1 assay readouts amongst the 22 task heads (outlined in black). When applying the 22 task heads to the 80 GDPa3 molecules, we also observed that 5 of the 8 assays had the highest Spearman ρ with a property-matched task head (Figure S2). Thus, AbLab task heads can transfer to new molecules measured with new assay protocols.

**Figure 7.**
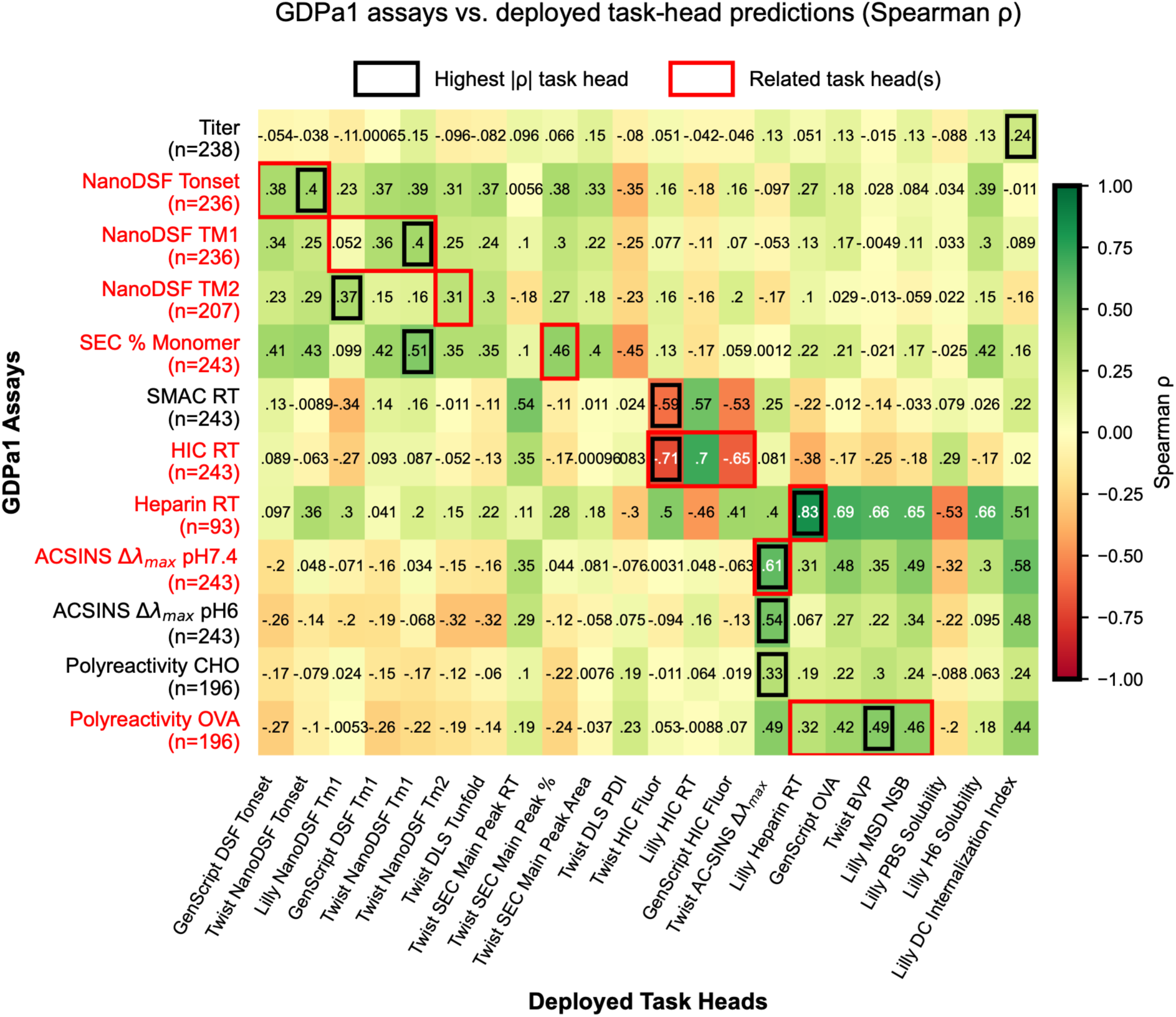
Spearman correlation between GDPa1 assay values (y-axis) and predictions from the 22 AbLab deployed task heads (x-axis). GDPa1 assays with related task heads from the same property group are marked in red, with corresponding columns outlined in red. The task head with the highest |Spearman ρ | per row is outlined in black.

#### Predictions from tasks measuring similar biophysical properties correlate with one another

Across related task heads in the same property group, predictions are correlated even if the assays used to measure those properties are different (Figure S3). For example, the PAIA HIC assays from Twist and GenScript measure hydrophobicity using a bead-depletion fluorescence readout in which lower fluorescence indicates higher hydrophobicity — the opposite sign convention from retention time in a column-based assay. Consistent with the different assay mechanisms, we find GDPa1 HIC RT is anticorrelated with the Twist and GenScript HIC Fluorescence predictions (ρ = −0.71, −0.65 respectively), but positively correlated with the Lilly column-based HIC RT head (ρ = 0.7). SMAC RT has no direct match amongst the 22 deployed heads, yet the Twist HIC Fluorescence head achieves ρ = −0.59, consistent with previous reports showing that HIC RT and SMAC RT are correlated (ρ = 0.78)^[17]^. The same trends hold for GDPa3 (Figures S2, S3).

Thermal stability tasks are also inter-correlated since these endpoints come from the same nanoDSF assay (Figure S3)^[33]^. Moreover, the peak-calling algorithm used to assign Tonset/Tm1/2/3 from the raw thermogram can vary across vendors and instruments. Thus, the rank-order of molecules by an AbLab Tm1 task head could be predictive of the rank-order by Tm2 on a different vendor, as was the case for GDPa1 (Figure 7). Similarly, the rank-order from the Twist Tonset task head was most predictive of rank-order by GDPa3 Tm1 (Figure S2).

The heparin, OVA, BVP, and MSD assays assess polyreactivity risk via non-specific and charge-driven binding to different reagents. We find that all four of these task heads produce inter-correlated predictions (Figure S3). For GDPa3 OVA polyreactivity, the GenScript OVA Norm task head (ρ = 0.50) is outperformed by the Lilly Heparin RT head (ρ = 0.60) (Figure S2). For GDPa1 OVA polyreactivity, the most correlated task head within the polyreactivity property group was Twist BVP (ρ = 0.49) (Figure 7).

In general, these results show that AbLab leverages task-task correlations to learn effective representations that can transfer to new assays and even to new properties. The task head with the highest Spearman correlation with a new assay will vary based on the specific antibodies being profiled. Indeed, for the same PROPHET-Ab assay, the task head with the highest Spearman correlation to GDPa1 (246 clinical-stage mAbs) was different from the task head with the highest Spearman correlation to GDPa3 (80 diverse mAbs) for all but two endpoints (Table S4).

#### Cross-vendor inference produces similar rank-order correlations to same-vendor fine-tuning

We next asked whether fine-tuning AbLab on GDPa1 could improve upon cross-vendor inference using existing Twist, GenScript, and Lilly heads. To fine-tune on a new assay, we create a new task head and task-specific instance scorer, and train them along with the shared trunk, which is initialized to its pretrained weights. The fine-tuning data was split 80/20 into training and validation sets based on sequence identity, where the validation set was used for early stopping. Six different fine-tuning strategies were employed: three different trunk training strategies with one of two task head initialization schemes. Task head weights are either randomly initialized or borrowed from a donor task head within the same property group with the highest Spearman correlation to the GDPa1 assay labels. The shared trunk is either (1) frozen, (2) allowed to update but with a 10-fold lower learning rate than that of the task head, or (3) allowed to update but with a L2-norm penalty on deviations from the trunk’s pretrained weights. Each GDPa1 assay is fine-tuned independently in a single-task fashion. Table 1 reports the highest Spearman rank correlation with the true GDPa3 assay values among all 6 GDPa1-fine-tuned models of each assay (“Best GDPa1 fine-tuned”). Table S5 shows the fine-tuning strategy that yielded the highest Spearman correlation with GDPa3 for each assay.

**Table 1.** Spearman ρ between GDPa3 true assay values and model predictions: mean rank order predicted by related task heads vs. the GDPa1-fine-tuned model with the highest Spearman correlation with GDPa3 (“best”) vs. the AbLab task head with the highest absolute value Spearman correlation with GDPa3 (zero-shot ceiling).

| **GDPA3 ASSAY** | **RELATED TASK HEADS** | **RANK ENSEMBLE** | **BEST GDPA1 FINE-TUNED** | **ZERO-SHOT CEILING** |
|---|---|---|---|---|
| Tonset (nanoDSF) | GenScript Tonset DSF, Twist Tonset nanoDSF | 0.42 | **0.43** | 0.41 |
| Tm1 (nanoDSF) | Lilly Tm1 nanoDSF, GenScript Tm1 DSF, Twist Tm1 nanoDSF | 0.40 | 0.52 | **0.55** |
| Tm2 (nanoDSF) | Twist Tm2 nanoDSF | 0.34 | 0.38 | **−0.42** |
| SEC % Monomer | Twist SEC % Monomer | 0.35 | **0.44** | 0.35 |
| SMAC RT | Lilly HIC RT, Twist HIC Fluorescence, GenScript HIC Fluorescence | 0.64 | 0.65 | **0.67** |
| HIC RT | Lilly HIC RT, Twist HIC Fluorescence, GenScript HIC Fluorescence | 0.62 | **0.66** | **0.66** |
| HAC RT | Lilly Heparin RT | 0.58 | 0.58 | **0.59** |
| AC-SINS Δλmax (pH 7.4) | Twist AC-SINS Δλmax (pH 7.4) | 0.32 | 0.29 | **0.32** |
| AC-SINS Δλmax (pH 6.0) | Twist AC-SINS Δλmax (pH 7.4) | 0.21 | 0.21 | **0.23** |
| Polyreactivity (CHO) | Lilly Heparin RT, Twist BVP, Lilly MSD NSB, GenScript OVA | 0.33 | 0.34 | **0.36** |
| Polyreactivity (OVA) | GenScript OVA, Lilly Heparin RT, Twist BVP, Lilly MSD NSB | 0.53 | 0.56 | **0.60** |

Treating GDPa3 as a blinded held-out set where the labels are unknown, the most reasonable zero-shot strategy is to use the mean rank order predicted by all related task heads in the same property group (Table 1). We find that this rank-order ensembling approach yields comparable Spearman correlations with the true assay labels to fine-tuning on GDPa1. Fine-tuning showed the largest improvements over rank ensembling for SEC % monomer and Tm1.

Except for Tonset and SEC % Monomer, the best fine-tuned models do not outperform the zero-shot AbLab task head with the highest Spearman correlation with GDPa3 (zero-shot ceiling). These results suggest that fine-tuning on the same vendor but with a different set of molecules (GDPa1) fails to improve AbLab’s generalization capability, which is already high thanks to the diversity of the training data.

Because deployed heads were trained on vendor-specific assay units, their raw predictions occupy a different numeric range than the true GDPa3 measurements (Figure 8). Fine-tuning on GDPa1 corrects this scale miscalibration, since the head is trained directly on PROPHET-Ab-scale labels, but does not improve rank-order correlation over zero-shot inference. For example, the GDPa1 fine-tuned HIC RT head shows R² = 0.26 with the true assay values but the same Spearman correlation as the zero-shot Lilly HIC RT head which was never trained on Ginkgo data.

**Figure 8.**
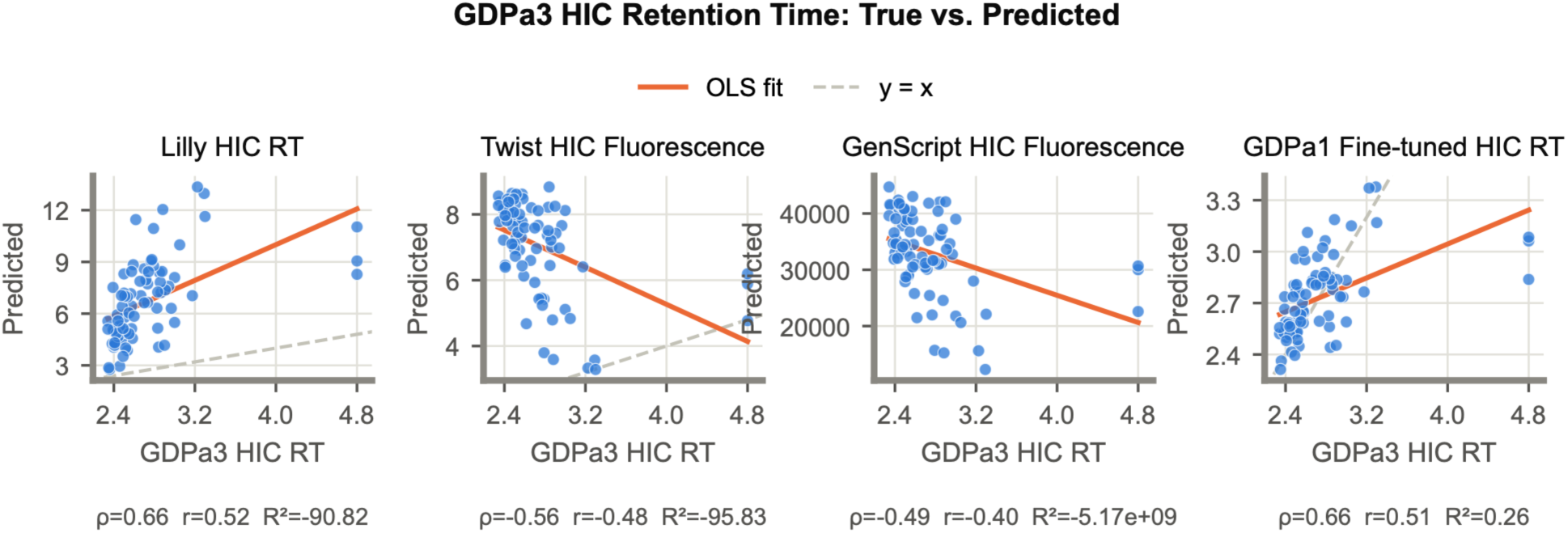
Predicted vs true GDPa3 HIC RT values across the Lilly, Twist, and GenScript AbLab task heads (first 3 panels). Strong rank correlation is preserved despite cross-vendor scale miscalibration (PAIA HIC fluorescence is anticorrelated with column-based retention time but both measure hydrophobicity). Fine-tuning the Lilly HIC RT task head on GDPa1 (fourth panel) improves scale calibration but not rank-order correlation.

## 6. Discussion

We present a novel multi-task architecture for learning shared representations of antibody sequences across heterogeneous datasets measuring different developability properties with different assay protocols. By modeling each (property, assay) endpoint using a separate task head on top of a shared encoder, AbLab can learn across diverse endpoints without forcing data harmonization and is thus amenable to federated training on partner-private datasets.

We trained and rigorously evaluated AbLab on multiple out-of-distribution splits, which were constructed by a new multi-task-aware splitting algorithm (MOAT). The intentionally diversified developability data that we generated for the purposes of model training enables AbLab to generalize to new molecules. The new release’s lightweight per-residue featurization, which captures biophysical descriptors and positional context within the sequence, matches the performance of the protein language model based encoding employed in the previous release. The main performance gains are due to the new model encoding not only the variable domain but also the constant regions of the sequence, which we show are important for predicting thermal stability. Moving away from PLM encoders also accelerates training and inference.

Multi-task learning benefits underpowered tasks without hurting performance on larger tasks, where single-task models are already performant. We note that single-task models can always be optimized on a particular large, diverse dataset to out-perform the AbLab multi-task model by, for example, choosing the best encoder for that task; however, single-task models are not amenable to federated training. TuneLab partner-contributed datasets may be as small as 125 molecules, and so we expect the multi-task model to benefit partner-private tasks. Future releases will continue to improve the ability of the foundation model (shared encoder) to transfer to more developability endpoints with smaller datasets.

Finally, we evaluated AbLab on the Ginkgo Datapoints (GDPa) AbDev competition training set (GDPa1) and held-out test set (GDPa3). We find that despite not being trained on any Ginkgo data, AbLab task heads transfer well to GDPa assays with zero-shot Spearman correlations nearing those of the competition winners^[32]^. We speculate that transferability is due to AbLab learning correlations between assays that measure similar biophysical properties but with different protocols.

Since each property (e.g. hydrophobicity) has 1-4 task heads available on AbLab across multiple vendors and assays, we recommend running inference on all of them and choosing the task head with the highest Spearman correlation to the labeled dataset of interest. For an unlabeled dataset, we suggest using the mean rank order predicted across related task heads of the same property group to triage candidates. Applying this rank order ensembling approach to the GDPa3 molecules leads to similar Spearman correlations with the true assay values compared to fine-tuning on GDPa1 (Table 1).

It is worth noting that the GDPa1 set of 246 therapeutic mAbs is sampled from a very different distribution than the 80 GDPa3 mAbs, which were sampled from the OAS, the same dataset from which the Twist and GenScript molecules were selected. This distribution shift could explain why fine-tuning on GDPa1 did not significantly improve performance over zero-shot inference on GDPa3. A fine-tuned model may perform better on a held-out set that is similar to the fine training dataset. In the federated setting, a partner’s antibody sequences are private to them and so the generalization capability of AbLab will depend on how divergent those sequences are from the training set.

## Intended use and limitations

AbLab outputs are computational predictions generated by a machine-learning model; they are not experimental measurements and should not be presented or relied on as such. Predictions are intended for research use to help prioritize candidates for experimental testing, and are not intended for regulatory, compliance, diagnostic, or clinical use or decision-making.

## Appendix

### A.1 Test-validation fold pairing

We select the validation folds for each test fold to minimize the total sequence-identity similarity between the two. Let ***M*** ∈ ℝ^10×10^ be the inter-fold similarity matrix, where ***M****_f_*_,g_ is the mean nearest-neighbor sequence similarity between folds *f* and *g*, symmetrized over both directions,

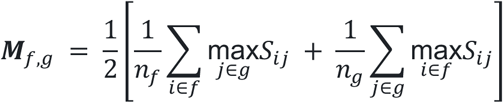

with ***M****_f_*_,*f*_ = 0, and *n_f_* and *n*_g_ denoting the number of molecules in folds *f* and *g*, respectively. We seek a permutation ***σ*** of the folds that assigns each test fold *f* a validation fold *σ*(*f*), minimizing the round’s total similarity

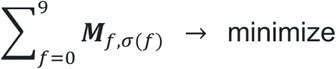

subject to three constraints: each fold is used as validation exactly once (***σ*** is a derangement), no fold is paired with itself, and no two held-out fold pairs coincide — so that the training sets are all distinct.

A single Hamiltonian cycle through the 10 folds is the simplest structure to satisfy the constraints. It visits every fold once and returns to the start, so it can’t contain a mutual pairing, and its 10 directed edges are exactly the 10 (test, validation) pairings. Its minimum-cost version is found exactly by the Held–Karp dynamic program. The output is one solve that assigns every validation fold simultaneously.

For the AbLab split (*N_C_* = 1530), the minimum-cost Hamiltonian cycle is

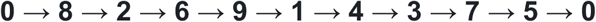

where each directed edge (*f* → *σ*(*f*)) is one (test, validation) pairing and its similarity cost is ***M****_f_*_,σ(*f*)_. Its mean validation↔test similarity is 0.752, compared with 0.771 from averaging over all 90 possible pairings.

**Table A1.** The 10 (test, validation) pairings selected for the AbLab split, ordered by OOD rank of the test fold.

| **SPLIT** | **TEST FOLD** | **TEST OOD** | **VAL FOLD** | **VAL OOD** | **VAL↔TEST SIM** |
|---|---|---|---|---|---|
| 1 | 0 | 0.7524 | 8 | 0.7845 | 0.7321 |
| 2 | 1 | 0.7606 | 4 | 0.7675 | 0.7244 |
| 3 | 2 | 0.7618 | 6 | 0.7726 | 0.7356 |
| 4 | 3 | 0.7619 | 7 | 0.7792 | 0.7699 |
| 5 | 4 | 0.7675 | 3 | 0.7619 | 0.7372 |
| 6 | 5 | 0.7695 | 0 | 0.7524 | 0.7232 |
| 7 | 6 | 0.7726 | 9 | 0.7961 | 0.7927 |
| 8 | 7 | 0.7792 | 5 | 0.7695 | 0.7555 |
| 9 | 8 | 0.7845 | 2 | 0.7618 | 0.7588 |
| 10 | 9 | 0.7961 | 1 | 0.7606 | 0.7891 |

**Table S1.** Binary biophysical features used to represent each residue in the sliding-window MIL (AbLab v2) model.

| **#** | **DESCRIPTOR** | **RESIDUES FOR WHICH DESCRIPTOR IS 1** |
|---|---|---|
| b1 | charge, positive | K, R, H |
| b2 | charge, negative | D, E |
| b3 | hydrophobic | A, V, I, L, M, F, W, Y, C |
| b4 | hydrophobicity, intermediate | G, S, T, P, H |
| b5 | hydrophilic | D, E, N, Q, K, R |
| b6 | size, small | A, G, S, T, P |
| b7 | size, medium | D, N, V, E, Q, H, I, L, M, K |
| b8 | size, large | F, R, W, Y |
| b9 | aromatic | F, W, H, Y |
| b10 | hydrogen-bond capable | D, E, N, Q, H, K, R, S, T, Y, W, C |
| b11 | hydrogen-bond donor only | K, R, W |
| b12 | hydrogen-bond acceptor only | D, E |
| b13 | hydrogen-bond donor and acceptor | S, T, Y, N, Q, H, C |
| b14 | polar, uncharged | S, T, N, Q, C, Y |

**Table S2.** The 36 sequence-derived biophysical features used in the AbLab v1 model (§3.2). Each feature is computed over one of the 8 antibody regions (6 CDRs + VH full + VL full).

| **FEATURE** | **WHAT IT MEASURES** |
|---|---|
| length | Sequence length (residue count) |
| frac_aliphatic | Fraction of residues that are A/I/L/V |
| frac_polar | Fraction of residues that are S/T/N/Q |
| frac_negative | Fraction of residues that are D/E |
| count_methionine | Raw count of M |
| count_tryptophan | Raw count of W |
| count_tyrosine | Raw count of Y |
| aromaticity | BioPython ProteinAnalysis.aromaticity() |
| instability_index | BioPython ProteinAnalysis.instability_index() |
| helix_fraction | BioPython secondary-structure fraction (helix) |
| turn_fraction | BioPython secondary-structure fraction (turn) |
| sheet_fraction | BioPython secondary-structure fraction (sheet) |
| net_charge | Sum of per-residue charge at pH 7.4 (K/R=+1, D/E=−1, H≈+0.1) |
| max_positive_run | Longest consecutive run of positively-charged residues |
| max_negative_run | Longest consecutive run of negatively-charged residues |
| max_hydrophobic_run | Longest consecutive run of hydrophobic residues (A/I/L/M/F/W/Y/V) |
| deamidation_sites_ng | Count of “NG” dipeptide motifs (Asn deamidation liability) |
| deamidation_sites_ns | Count of “NS” dipeptide motifs (Asn deamidation liability) |
| aspartate_sites | Count of “DG”/“DS”/“DP” dipeptide motifs (Asp isomerization/cleavage liability) |
| n_terminal_q | 1 if the sequence starts with Q, else 0 |
| n_terminal_e | 1 if the sequence starts with E, else 0 |
| oxidation_met_aromatic | Count of Met residues adjacent to an aromatic (W/F/Y) |
| deamidation_nt | Count of “NT” dipeptide motifs |
| isomerization_dt | Count of “DT” dipeptide motifs |
| isomerization_dd | Count of “DD” dipeptide motifs |
| pi_cation_motifs | Count of aromatic (W/F/Y) residues adjacent to a cation (K/R) |
| salt_bridge_motifs | Count of acidic (D/E) residues adjacent to a basic (R/K) |
| gly_pro_clusters | Count of Gly/Pro clustering motifs |
| consecutive_glycine | Count of consecutive-glycine runs |
| trp_adjacent_charged | Count of Trp residues adjacent to a charged residue |
| hydrophobicity_profile_mean | Mean of a 5-residue sliding-window Kyte–Doolittle hydrophobicity profile |
| hydrophobicity_profile_max | Max of the same sliding-window hydrophobicity profile |
| hydrophobicity_profile_range | Range (max−min) of the same profile |
| charge_profile_variance | Variance of a 5-residue sliding-window charge profile |
| flexibility_profile_mean | Mean of a 5-residue sliding-window backbone-flexibility profile |
| **FEATURE** | **WHAT IT MEASURES** |
| interface_aromatic_count | Count of aromatic residues at VH–VL interface positions (position-specific; computed only for Heavy_Full/Light_Full, zero-filled for CDR instances) |

**Table S3.** Architecture and training hyperparameters used in AbLab v2 vs AbLab v1.

| **HYPERPARAMETER** | **ABLAB V2** | **ABLAB V1** |
|---|---|---|
| instance featurization | 19-d biophysical binary + region/chain flags | AbLang (768-d) + 36-d biophysical seq features (804-d) |
| window size h / stride s | 30 / 1 | n/a (8 fixed regions) |
| shared-trunk hidden dim | 256 | 128 |
| task-head hidden dim | 128 | 64 |
| task-head input dim | 276 (256 pooled + 20 const-region) | 128 (pooled bag embedding only) |
| activation | GELU | ReLU |
| dropout | 0.3 | 0.3 |
| learning rates lr_trunk / lr_head | 1e-3 / 1e-2 | 1e-3 / 1e-2 |
| weight decay | 1e-4 | 1e-4 |
| warmup epochs | 10 | 10 |
| phase1 epochs / patience | 500 / 50 | 2000 / 200 |
| phase2 epochs / patience | 500 / 50 | 3000 / 300 |
| batch size | 32 | 32 |

**Figure S1.**
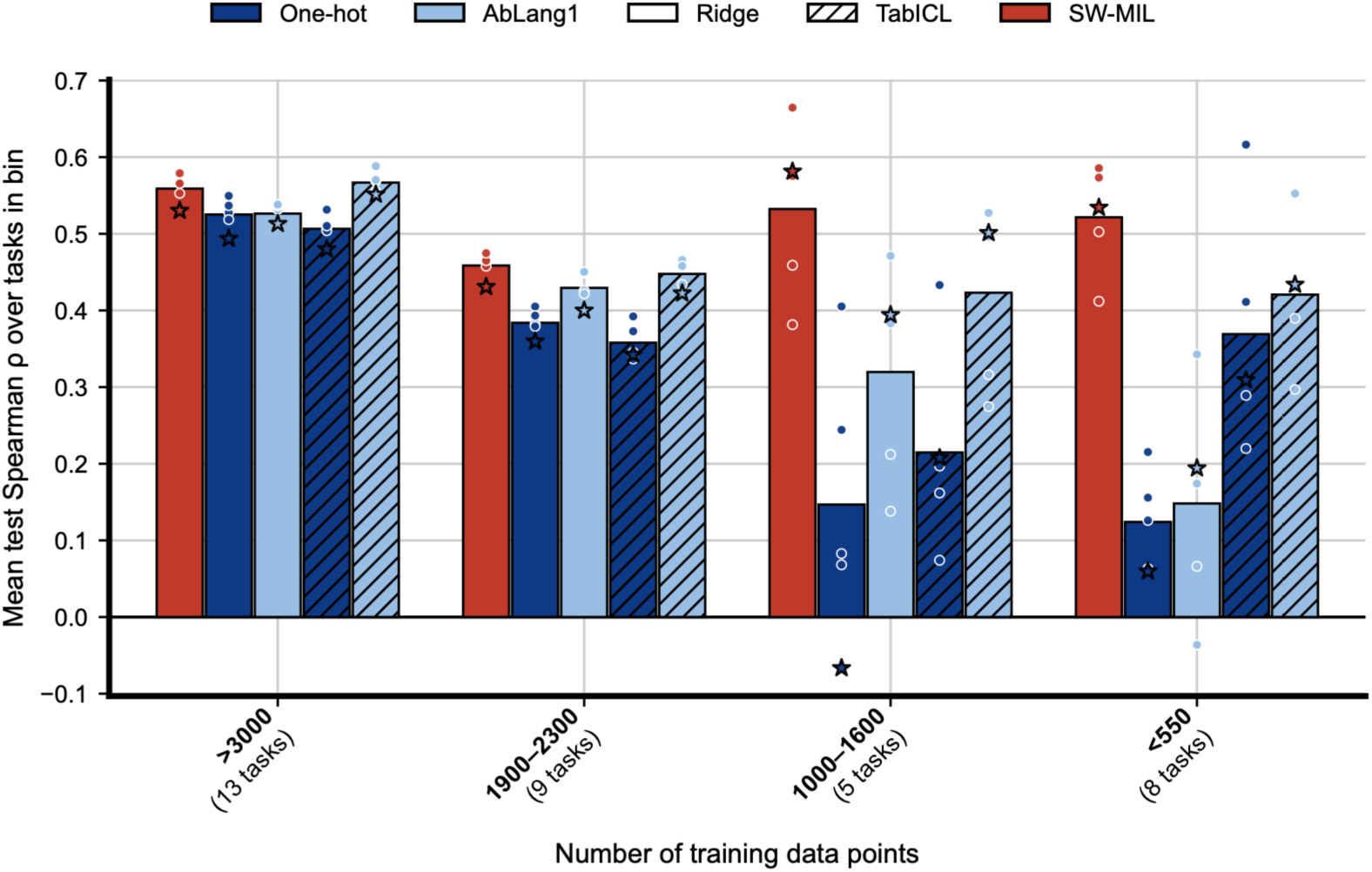
Mean test set Spearman correlation over the tasks in each training dataset size bin, for AbLab v2 (SW-MIL) and four single-task baselines. Bar heights are the mean across the five development splits; circles show the per-split ρ (each the mean over the bin’s tasks), and the star marks the deployed model (split 1). Each baseline fits one independent model per task: ridge regression (penalty chosen on the validation set) or TabICL v2 (no hyperparameter tuning). Both use either one-hot (IMGT-aligned) or AbLang1 Fv features, concatenated with one-hot encodings of the five constant-region segments (CH1, hinge, CH2, CH3, CL). For TabICL, the Fv features were first reduced to 128 principal components.

**Figure S2.**
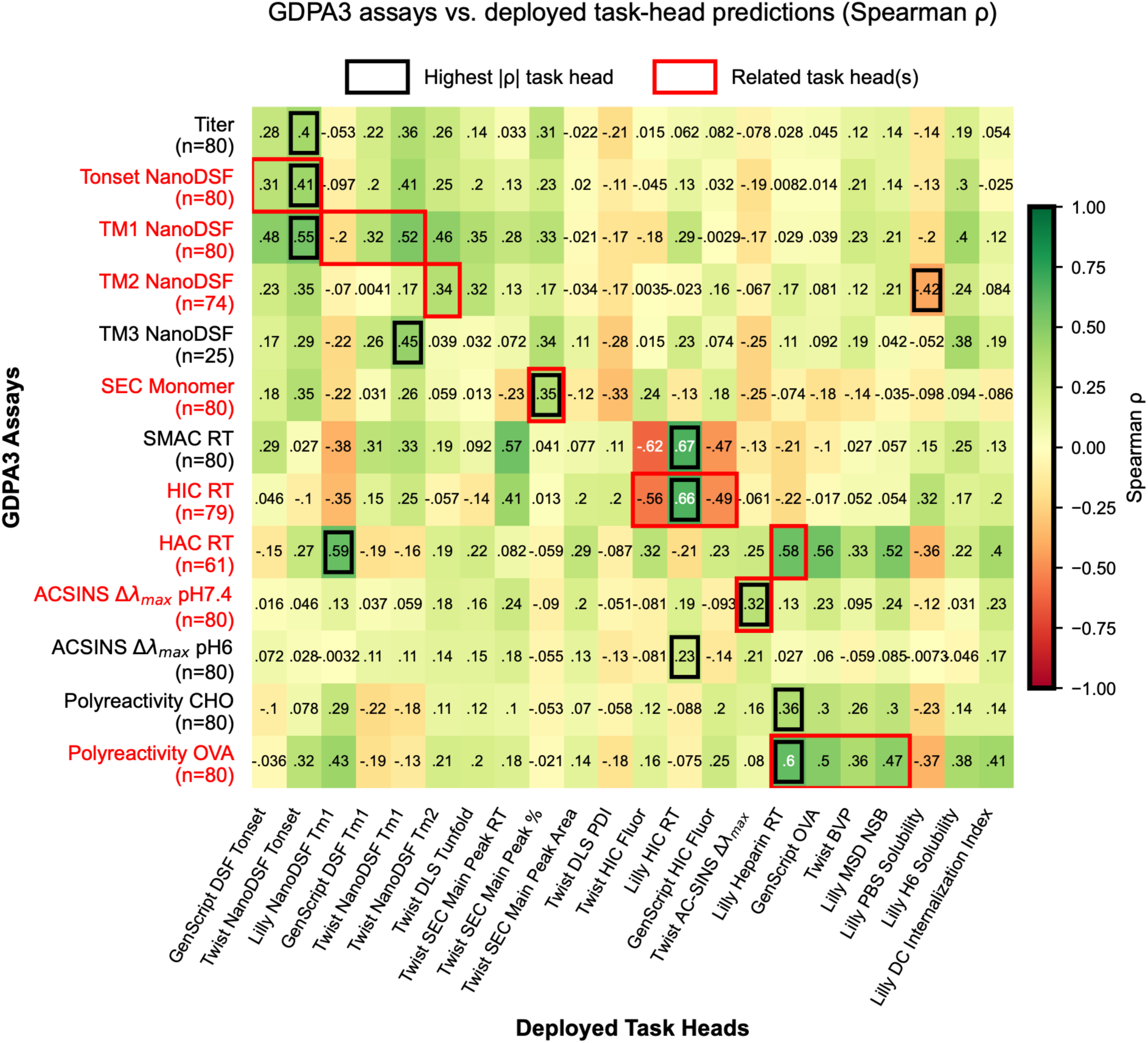
Spearman correlation between 13 GDPa3 assays (y-axis) and the 22 AbLab deployed task heads (x-axis). GDPa3 assays with related task heads from the same property group are marked in red, with corresponding columns outlined in red. The task head with the highest |Spearman ρ | per row is outlined in black.

**Figure S3.**
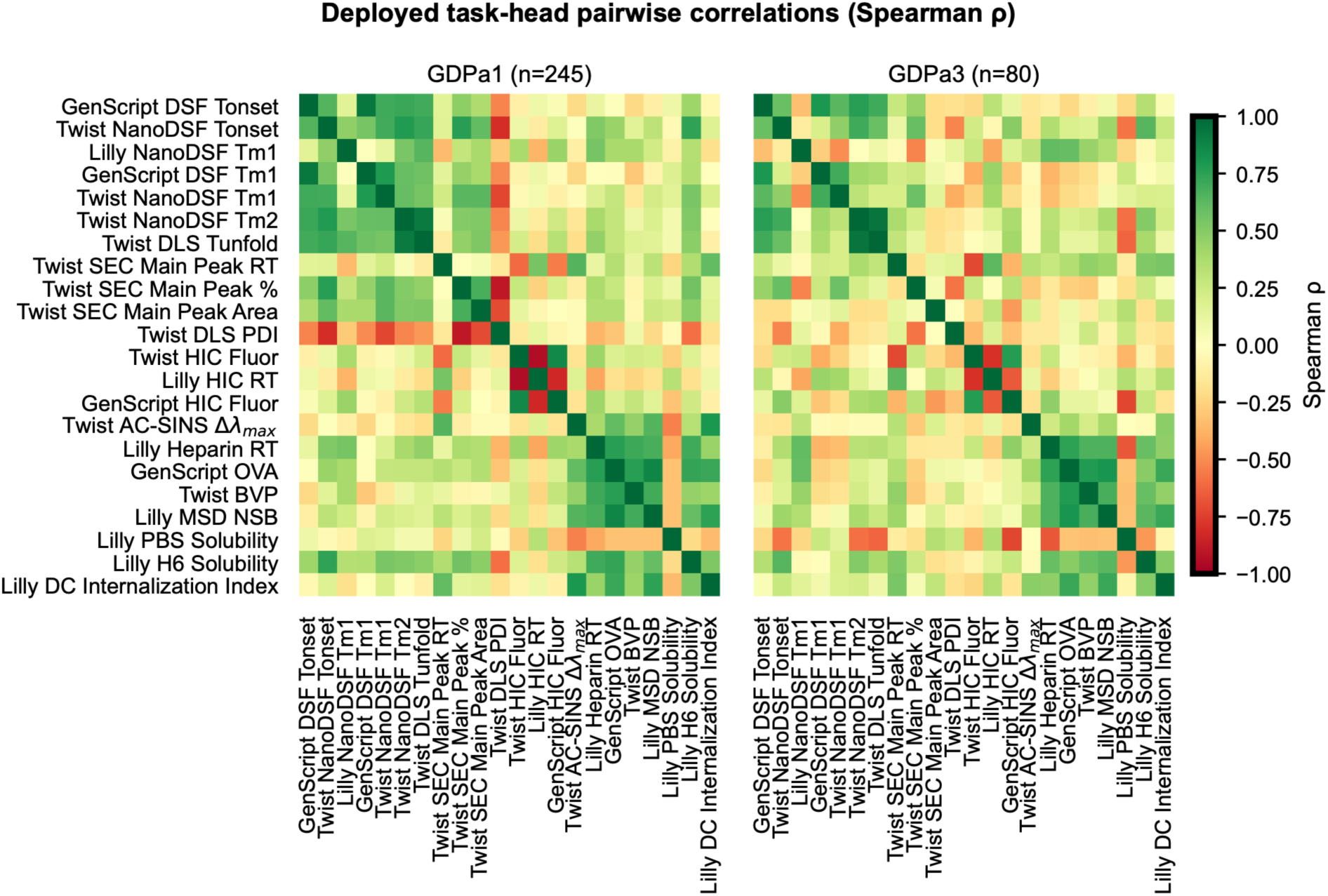
Pairwise Spearman correlations between the 22 AbLab task head predictions on GDPa1 (left) and GDPa3 (right) mAbs. Predicted thermal stability properties (Tonset, Tm1, Tm2, Tunfold) are intercorrelated, as are the 3 HIC heads (Lilly, GenScript, Twist), and the polyreactivity heads (Lilly Heparin RT, GenScript OVA, Twist BVP, and Lilly MSD NSB).

**Table S4.** For each Ginkgo assay, the AbLab task head that achieves the highest absolute value Spearman correlation on GDPa1 and GDPa3.

| **GDPA ASSAY** | **GDPA1 BEST HEAD** | **GDPA1 ρ** | **GDPA3 BEST HEAD** | **GDPA3 ρ** | **HEADS MATCH?** |
|---|---|---|---|---|---|
| Tonset (nanoDSF) | Twist Tonset nanoDSF | 0.40 | Twist Tonset nanoDSF | 0.41 | **Yes** |
| Tm1 (nanoDSF) | Twist Tm1 nanoDSF | 0.40 | Twist Tonset nanoDSF | 0.55 | No |
| Tm2 (nanoDSF) | Lilly Tm1 nanoDSF | 0.37 | Lilly PBS PEG Solubility | -0.42 | No |
| SEC % Monomer | Twist Tm1 nanoDSF | 0.51 | Twist SEC % Monomer | 0.35 | No |
| SMAC RT | Twist HIC Fluorescence | -0.59 | Lilly HIC RT | 0.67 | No |
| HIC RT | Twist HIC Fluorescence | -0.71 | Lilly HIC RT | 0.66 | No |
| HAC RT | Lilly Heparin RT | 0.83 | Lilly Tm1 nanoDSF | 0.59 | No |
| AC-SINS Δλmax (pH 7.4) | Twist AC-SINS Δλmax (pH 7.4) | 0.61 | Twist AC-SINS Δλmax (pH 7.4) | 0.32 | **Yes** |
| AC-SINS Δλmax (pH 6.0) | Twist AC-SINS Δλmax (pH 7.4) | 0.54 | Lilly HIC RT | 0.23 | No |
| Polyreactivity (CHO) | Twist AC-SINS Δλmax (pH 7.4) | 0.33 | Lilly Heparin RT | 0.36 | No |
| Polyreactivity (OVA) | Twist BVP ELISA | 0.49 | Lilly Heparin RT | 0.60 | No |

**Table S5.**
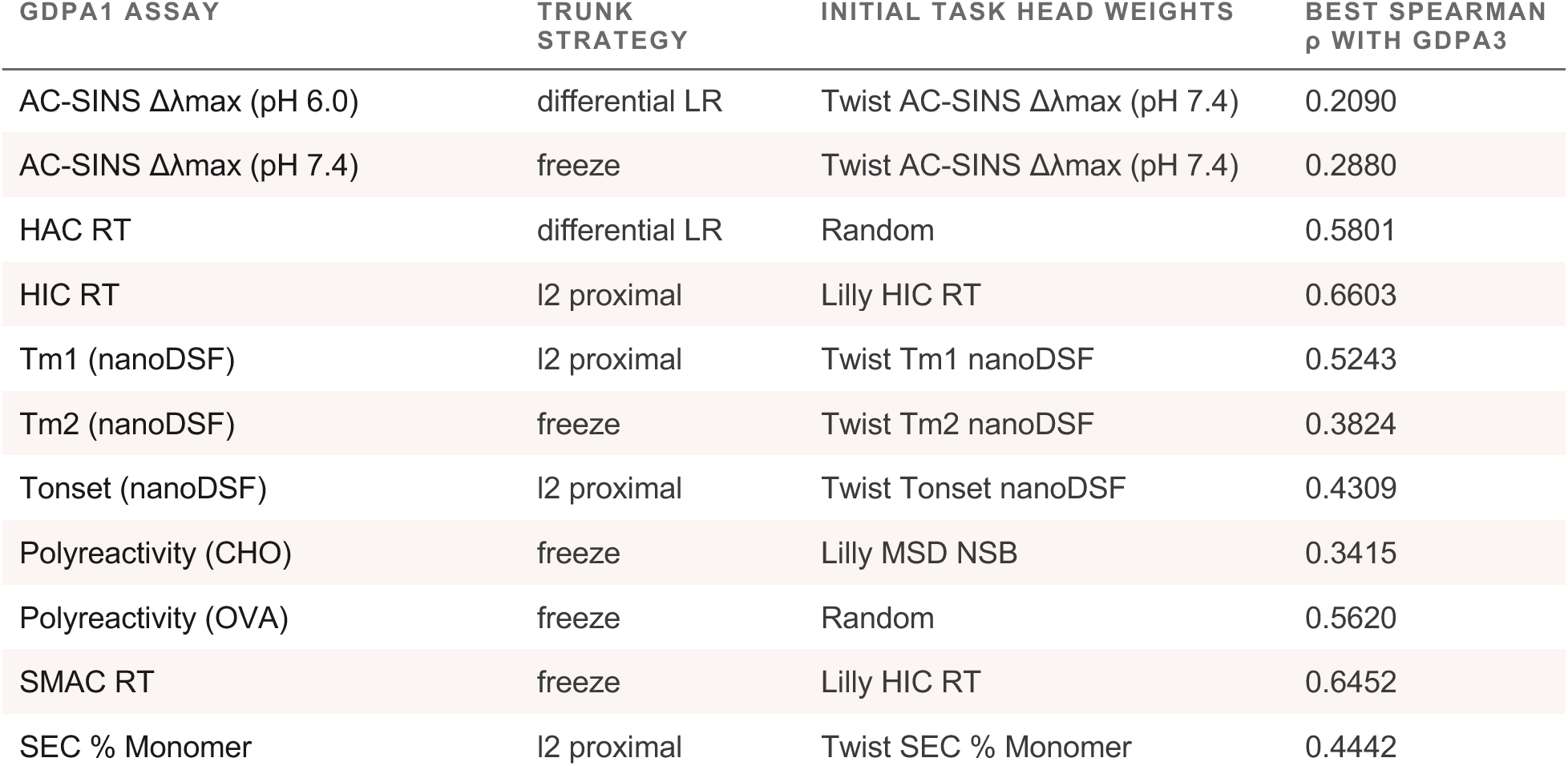
Fine-tuning strategy that yielded the highest Spearman ρ with the true GDPa3 assay values for each GDPa1-fine-tuned assay (see Table 1). Trunk strategy: freeze, the shared trunk is frozen; differential LR, the trunk is allowed to update but with a 10-fold lower learning rate than that of the task head; l2 proximal, the trunk is allowed to update but with an L2-norm penalty on deviations from its pretrained weights. Initial task head weights are either randomly initialized (Random) or borrowed from the donor task head within the same property group with the highest Spearman correlation to the GDPa1 assay labels.

| **GDPA1 ASSAY** | **TRUNK STRATEGY** | **INITIAL TASK HEAD WEIGHTS** | **BEST SPEARMAN ρ WITH GDPA3** |
|---|---|---|---|
| AC-SINS Δλmax (pH 6.0) | differential LR | Twist AC-SINS Δλmax (pH 7.4) | 0.2090 |
| AC-SINS Δλmax (pH 7.4) | freeze | Twist AC-SINS Δλmax (pH 7.4) | 0.2880 |
| HAC RT | differential LR | Random | 0.5801 |
| HIC RT | l2 proximal | Lilly HIC RT | 0.6603 |
| Tm1 (nanoDSF) | l2 proximal | Twist Tm1 nanoDSF | 0.5243 |
| Tm2 (nanoDSF) | freeze | Twist Tm2 nanoDSF | 0.3824 |
| Tonset (nanoDSF) | l2 proximal | Twist Tonset nanoDSF | 0.4309 |
| Polyreactivity (CHO) | freeze | Lilly MSD NSB | 0.3415 |
| Polyreactivity (OVA) | freeze | Random | 0.5620 |
| SMAC RT | freeze | Lilly HIC RT | 0.6452 |
| SEC % Monomer | l2 proximal | Twist SEC % Monomer | 0.4442 |

## Notes

https://tunelab.lilly.com/products

### Competing Interest Statement

All authors are employees of Eli Lilly and Company and may own stock in the company. The Lilly TuneLab platform, in which the methods described here are deployed, is developed and operated by Eli Lilly and Company.

